# Cyc-GBE: Group-Balanced Heterogeneous Ensembling for Cyclic Peptide PAMPA Permeability Prediction

**DOI:** 10.64898/2026.12.12.773509

**Authors:** Zhenglin Xiang, Zhenghang Chen

**Author notes:** **Corresponding author:** Zhenghang Chen, School of Computer Science (National Pilot Software Engineering School), Beijing University of Posts and Telecommunications, Beijing 100876, China.

## Abstract

**Introduction/Objective:** Large chemical series can dominate training data for cyclic peptide permeability prediction. We developed `Cyc-GBE` to improve accuracy across structure groups in the parallel artificial membrane permeability assay (PAMPA).

**Methods:** We evaluated 4,906 cyclic peptides from 404 structure groups across three whole-group holdout folds and three random seeds. The five-member ensemble combined two CatBoost configurations weighted by inverse powers of group size, a fully fine-tuned dual-expert model, Chemprop D-MPNN, and TabularResNet. We compared fixed weights with weights fitted solely on checkpoint selection sets.

**Results:** The fixed-weight ensemble achieved a group-weighted mean absolute error (MAE) of 0.37267 versus 0.38899 for the strongest individual model (paired 95% confidence interval for the reduction, 0.00792–0.02465). Its molecule-weighted MAE was 0.37558, and its group-weighted success rate was 85.89% at a tolerance of 0.7 log units. Group MAE was 0.37235 after excluding the largest series. Full fine-tuning outperformed frozen residual adaptation.

**Discussion:** The tree model performed best with compact two-dimensional inputs, and the selected deep graph and tabular models used curated chameleonic features. In cross-source tests, the four-member 2D variant `(Cyc-GBE-2D)` had its highest group MAE when trained on the two dominant sources and evaluated on the remaining 14.

**Conclusion:** Group-balanced weighting and heterogeneous ensembling improved group-weighted accuracy in this retrospective cohort. Assay differences remain a limitation for cross-source transfer.

## 1 Introduction

Macrocyclic peptides can bind targets with extended interaction surfaces, including protein–protein interfaces [1–3]. Poor membrane permeability nevertheless restricts the use of many such compounds against intracellular targets. Cyclic peptides often lie beyond the ranges described by Lipinski and Veber [4–6]. Their conformational preferences can alter the exposure of backbone amides and other polar groups as the environment changes [7–12]. Matched series illustrate the range of structural changes associated with permeability. Backbone methylation and stereochemical changes can shift the conformational ensemble [13, 14]. Other series have achieved oral exposure without relying on the same methylation pattern [15, 16]. Permeability has also been explored across lariat and saddle-shaped macrocycles. These examples motivate using both local chemical information and whole-molecule properties. The parallel artificial membrane permeability assay (PAMPA) measures passive transport across an artificial membrane under a specified protocol [17, 18]. Studies of PAMPA have shown that the lipid organization of artificial barriers and the effects of pH can depend on the assay design [19, 20]. Permeability models developed for one assay setting may consequently require evaluation before use in another [21]. CycPeptMPDB brings together experimental cyclic peptide permeability records [22], allowing models to prioritize molecules before synthesis and assaying.

CycPeptMP combined atom-, monomer-, and peptide-level features [23]. Multi_CycGT fused a sequence transformer with a graph convolutional network [24], and Cabezón et al. compared augmentation, representations, and architectures [25]. Image–sequence fusion and multi-source fusion offer other ways to combine peptide representations [26, 27]. Gradient-boosted decision trees including XGBoost [28], LightGBM [29], and CatBoost [30] also provide strong tabular baselines for molecular property prediction. Liu et al. benchmarked 13 methods across 5,758 cyclic peptides and 5,826 samples after accounting for repeated measurements, with the studied chemical space focused on six-, seven-, and ten-residue peptides [31]. Conformational resources such as CREMP [32] and CycPeptMPDB-4D [33], and three-dimensional predictors such as CPMP [34], provide ways to incorporate explicit structural information. Molecular dynamics, descriptor analyses, and matched chemical modifications provide related evidence on the association of permeability with lipophilicity, hydrogen-bonding capacity, and conformational preferences [35–37]. Work on mechanism-informed graph models also provides examples of combining learned molecular representations and physicochemical information [38].

Two aspects of the prediction task affect our design. Local stereochemical features and whole-molecule physicochemical properties encode different information. A shallow message-passing model aggregates neighborhoods within a limited number of steps. It can therefore miss long paths through a macrocycle, even though deeper directed graph models can address parts of this problem [39–42]. A second issue is the distribution of related molecules. The largest group in our dataset contains 22.4% of all molecules, whereas 206 singleton groups account for 51.0% of the 404 groups (Fig. 1a). Scaffold holdouts prevent reuse of a group across roles within a fold, while group-weighted evaluation limits the contribution of any one series to the headline metric [43–45]; however, molecule-weighted training losses still allow large series to dominate gradients and tree splits unless explicitly balanced. Alternative splitting strategies explicitly address similarities across partitions, and benchmarks on small molecules have demonstrated the importance of how distribution shift is defined [46–49]. Substantial residual similarity can still occur across groups.

**Figure 1:**
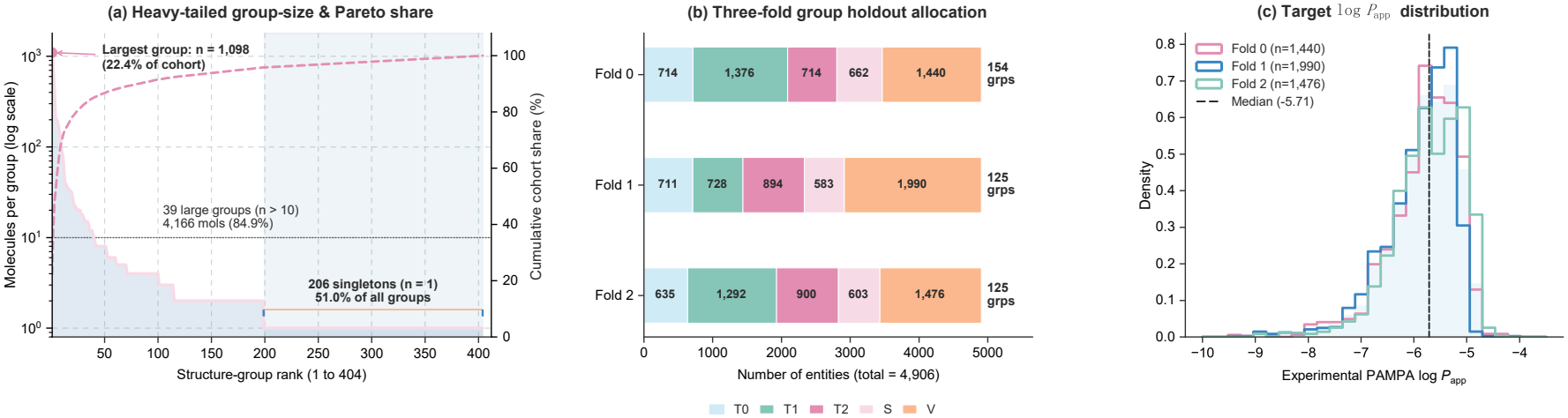
Cohort structure-group distribution and three-fold holdout design (*N* = 4,906 entities, 404 structure groups). (a) Heavy-tailed rank–size curve (solid blue, left log axis) and cumulative Pareto cohort share (dashed amber, right axis) across all 404 groups, highlighting the largest congeneric family (*n* = 1,098, 22.4%), 39 large groups (*n >* 10, 84.9% of molecules), and the shaded singleton plateau (206 scaffolds with *n* = 1, 51.0% of all groups). (b) Exact entity allocation across inner training folds (*T*_0_, *T*_1_, *T*_2_), checkpoint selection (*S*), and held-out assessment (*V*) in each outer fold, with held-out structure-group counts annotated on the right (154, 125, and 125 groups). (c) Experimental PAMPA log *P*_app_ density across the three outer assessment sets (cohort median *−*5.71).

We propose `Cyc-GBE`, a two-dimensional prediction method with separate fingerprint and physicochemical experts, and extend it into a group-balanced multi-paradigm framework. In the dual-expert protocol, a base encoder and prediction head are trained for each expert, after which the encoder is frozen and a residual adapter is updated jointly with the prediction head before fitting a convex combination of the two scores on held-out training predictions; we then augment this design with inverse-group-size weighted gradient-boosted trees, end-to-end full fine-tuning, and cross-paradigm ensembling. Here we address four core questions on identical structure-group splits. First, how do group-weighted gradient-boosted decision trees (`CatBoost`, `XGBoost`, `LightGBM`) and modern deep architectures (`Chemprop` D-MPNN, `TabularResNet`) compare against the frozen-encoder residual-adapter neural variant (`Adapter-MLP`, *A*_1_), `RF-208`, and `CPMP`? Second, does the residual adapter add value over capacity-matched head-only controls, and does unfreezing the encoders via end-to-end full fine-tuning (`FullFT`) improve or degrade small-scaffold generalization? Third, do parsimonious eight-descriptor 2D representations outperform 208-descriptor sets and direct 3D/MD feature concatenation across model families? Fourth, how does our heterogeneous ensemble combining orthogonal paradigms perform across group-size strata, leave-largest-group-out sensitivity, virtual screening enrichment, and the empirical reference from repeat PAMPA measurements? We report primary structure-group-weighted error alongside molecule-weighted metrics so that readers can assess both targets of evaluation.

## 2 Materials and Methods

### 2.1 Dataset curation, structure-group holdout, and repeat measurements

We extracted cyclic peptide records from the 22 October 2026 snapshot of CycPeptMPDB [22], retaining one quantitative PAMPA log *P*_app_ measurement per distinct molecular entity on the reported log_10_ scale and excluding two records with unresolved chemical identities. For the role of structure curation in QSAR, see [50]. This yielded 4,906 unique cyclic peptide entities with a median log *P*_app_ of *−*5.71 (Fig. 1c). To construct scaffold-disjoint splits [43, 44] that prevent congeneric series from straddling training and evaluation sets, we ignored stereochemistry, linked entities sharing a parent structure or Bemis–Murcko scaffold [51], and defined each connected component as a structure group. This produced 404 structure groups with a pronounced heavy-tailed size distribution (Fig. 1a): the largest group contains 1,098 molecules (22.4% of the cohort), 39 large groups (*n >* 10) contain 4,166 molecules (84.9%), 159 medium groups (2 *≤ n ≤* 10) contain 534 molecules, and 206 groups are singletons (*n* = 1).

We partitioned the 404 groups into three outer holdout folds, assigning whole groups to training (*T*), early-stopping checkpoint selection (*S*), and held-out assessment (*V*) (Fig. 1b). Across Folds 0, 1, and 2, *V* contains 1,440, 1,990, and 1,476 molecules (154, 125, and 125 groups, respectively), covering all 4,906 entities and 404 groups exactly once. Within each outer *T*, we further defined three structure-group-disjoint inner folds (*T*_0_, *T*_1_, *T*_2_) for out-of-fold stacking. Because this cohort has prior project-level evaluation history and overlapping development sets across outer folds, the benchmark constitutes a controlled retrospective evaluation.

The prediction target is the quantitative database record on the reported base-ten scale. A molecular entity contributes one target and one prediction per seed. Repeated measurements therefore do not receive additional weight in the final scores. The retained measurements span 16 registered sources. Townsend and Kelly together account for 3,982 of the 4,906 entities (81.17%). We retain the measurement associated with the frozen entity record so that every baseline is evaluated against the same magnitude and assay source. We examined 6,922 PAMPA measurement records representing 6,858 distinct molecular entities in the master curation table. Fifty entities had 2–7 records each, yielding 95 within-entity pairs. The mean absolute pairwise difference was 0.6963 log units (median 0.55, mean within-entity SD 0.464, mean range 0.709). We report 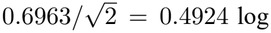 units as a descriptive reference. Of the 95 pairs, 31 shared a registered source (mean absolute difference 0.5413) and 64 differed in source (0.7714). Registered sources identify provenance; they do not establish matched assay conditions or isolate their effects.

We use two different treatments of stereochemistry for different purposes. When assigning split groups, the parent and scaffold links deliberately ignore stereochemical distinctions so that stereoisomers associated with the same grouping rule cannot occupy different roles in an outer fold. When constructing input features, the fingerprint retains chirality. A structure group can link molecules through intermediate parent or scaffold matches. Its boundary is consequently defined by the connected component of the grouping graph. We use that component as the unit for holdout, for weighting the group metrics, and for resampling the assessment set.

### 2.2 Compact 2D representations, macrocycle descriptors, and residual adaptation

Given a 2D cyclic peptide structure, our predictors model passive membrane permeability log *P*_app_, denoted *y*_*i*_ (Fig. 2b). To capture both fine-grained stereochemical topology and macrocycle-scale physicochemical balance without incurring the variance of shallow graph encoders, we construct two complementary 2D representations:

**Figure 2:**
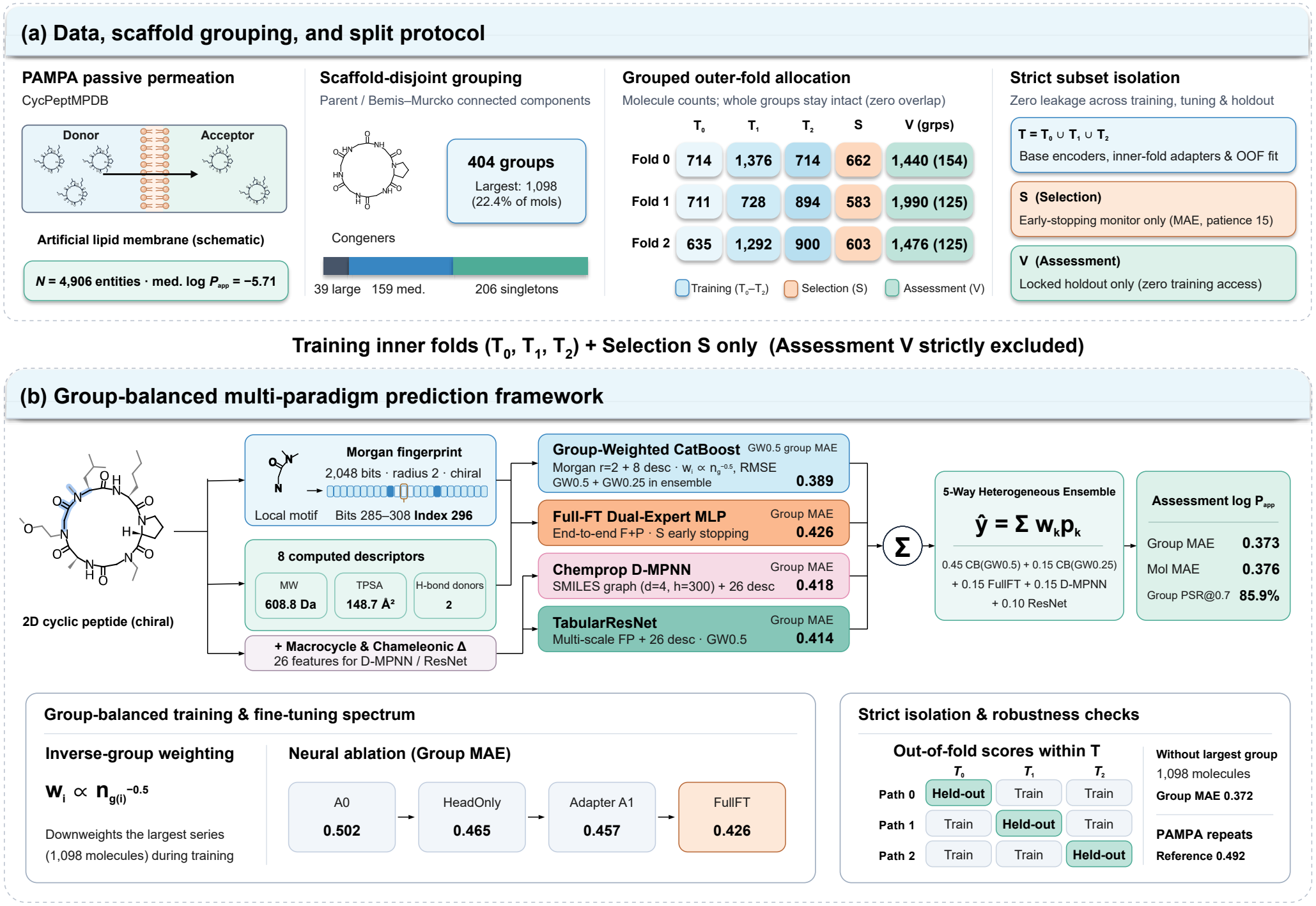
Overview of `Cyc-GBE`. (a) PAMPA records from CycPeptMPDB (*N* = 4,906, median log *P*_app_ = *−*5.71) form 404 structure groups (206 singletons) based on connected components linking shared parents or Bemis–Murcko scaffolds. The three outer folds keep groups disjoint across training (*T*_0_–*T*_2_), checkpoint selection (*S*), and assessment (*V*). (b) Four model families provide five ensemble members: two group-weighted CatBoost configurations, a fully fine-tuned dual-expert MLP, Chemprop D-MPNN, and TabularResNet. The equation and assessment metrics use the fixed-weight ensemble. The lower panels show inverse-group weighting, the neural ablation, inner-fold isolation, and the assessment excluding the largest series. The value 0.492 is the empirical repeat-measurement reference. In the fixed-weight workflow shown, *S* is used for checkpoint selection. The separate *S*-fitted variant also uses *S* for ensemble fitting.

- **Fingerprint representation (***F* ): Encodes local stereochemical neighborhoods via a 2,048-bit Morgan fingerprint with radius 2, preserving chirality and bond types [52, 53]. In the dual-expert neural architecture, a multilayer perceptron (MLP) encoder (2048 *→* 128 *→* 64 with ReLU, dropout 0.1 [54], and LayerNorm) maps the bit vector to a 64-dimensional embedding *z*_*iF*_, followed by a scalar prediction head (64 *→* 64 *→* 1) outputting *p*_*iF*_. The base fingerprint expert is trained for four epochs.
- **Physicochemical descriptor representation (***P* ): Encodes macrocycle-scale polarity and lipophilicity via eight RDKit-computed global descriptors standardized on each training subset: molecular weight (MW), exact mass, Wildman–Crippen log *P* [55], topological polar surface area (TPSA) [56], hydrogen-bond donor count (HBD), hydrogen-bond acceptor count (HBA), rotatable bond count [4, 5], and formal charge. An analogous MLP encoder (8 *→* 128 *→* 64) and scalar head (64 *→* 64 *→* 1) produce *z*_*iP*_ and *p*_*iP*_, base-trained for 10 epochs.

To evaluate feature parsimony and conformational signals systematically across model families, we also constructed: (i) the full 208-descriptor RDKit vector (`Desc208`, clipped at *±*10^9^ in `float64` to prevent `Ipc` numerical overflow); (ii) multi-scale chiral fingerprints combining Morgan *r* = 1 (512 bits), *r* = 2 (2,048 bits), *r* = 3 (1,024 bits), MACCS (167 bits), and AtomPair (1,024 bits); (iii) 10 macrocycle-specific 2D descriptors (ring count, maximum ring size, aromatic/aliphatic ring counts, Fsp^3^, amide and *N*-methylated amide counts, *N*-Me fraction, HBD/TPSA ratio, and heavy-atom count); and (iv) 8 solvent-adaptive chameleonic delta features (Δ_water*−*hexane_ for *R*_*g*_, total SASA, polar NOS SASA, polar SASA fraction, intramolecular H-bond contacts, cis-amide fraction, plus static 3D PSA water–CHCl_3_ delta), alongside direct 50-feature MD and static 3D PSA concatenation controls.

In the frozen-encoder residual-adapter neural variant (`Adapter-MLP`, *A*_1_), both base encoders are frozen after initial training within the relevant training subset and each branch *j ∈* {*F, P*} is adapted via a lightweight residual adapter *a*_*j*_ [57, 58] jointly trained with an updated prediction head 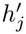 :

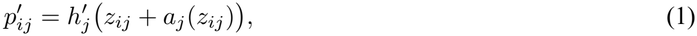

where *a*_*j*_ is a 64 *→* 128 *→* 64 residual MLP with a ReLU activation whose output linear layer is zero-initialized so that training starts smoothly from the exact base representation *z*_*ij*_, and 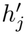 is initialized from the base expert’s head weights. In each inner-fold path *m ∈* {0, 1, 2}, we update *a*_*j*_ and 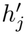 *exclusively* on the two training inner folds (update[*m*] = *T \ T*_*m*_), explicitly asserting zero overlap with the held-out inner fold *T*_*m*_, selection set *S*, and assessment set *V*. Adaptation minimizes standardized target squared error using AdamW [59] (learning rate 10^*−*3^, weight decay 10^*−*4^, batch size 64) for up to 100 epochs with early stopping (patience 15) monitored by MAE on *S*.

Input scaling for the descriptor branch and the target scaling used in adaptation are determined strictly from the fitting subset for that path. Each path starts from its own base expert trained on the same subset. The base encoder is then frozen in *A*_1_ (or unfrozen in `FullFT`), and the base head parameters initialize the adapted head. The zero output of the adapter at initialization makes the input to the head identical to the original embedding at that point. During adaptation, the selection set provides the checkpoint criterion. The inner held-out set supplies scores for fitting fusion weights, and the outer assessment set is scored after checkpoint and weight selection. The procedure repeats for each of the three inner paths in each outer fold and seed.

### 2.3 Group-balanced objectives, out-of-fold fusion, and heterogeneous ensembling

Because large scaffold families can bias both molecule-weighted training and complex meta-learners, the dual-expert neural module first combines adapted branch scores via low-variance, simplex-constrained stacked regression [60, 61]. Each inner path *m ∈* {0, 1, 2} scores its held-out inner fold *T*_*m*_ using adapted experts trained strictly on *T \ T*_*m*_ (Fig. 2b, bottom-right). Pooling the out-of-fold prediction vectors 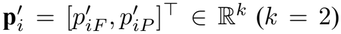 across all *i ∈ T*, it solves:

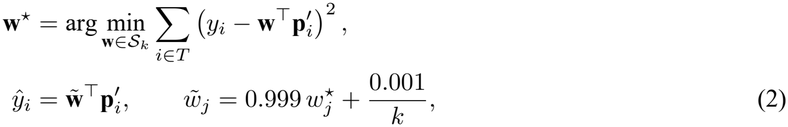

where 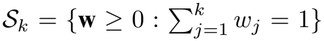. For each outer fold and random seed, a single convex weight vector 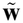 is locked and shared across all molecules. At inference on held-out *V*, predictions from the three inner-fold paths are fused and averaged within each seed before joining experimental labels.

The simplex constraint keeps both weights nonnegative and their sum equal to one. Thus the fused score lies between the branch scores for each prediction. The small uniform term moves a solution on the boundary into the simplex interior and keeps the log-weight offset defined for the gating ablation. As in Eq. (2), each molecule in the pooled training predictions contributes one residual to the least-squares objective, whereas we use group weighting when evaluating the assessment predictions. A large series can therefore influence the unweighted fusion estimate even though it has the same weight as a singleton in the primary evaluation metric.

Generating the out-of-fold scores and applying the fitted weights are separate operations. In training, each molecule’s score is generated by the inner path for which that molecule’s group is held out. At assessment, every path can score each molecule in the outer held-out set, and the three fused outputs are averaged. To directly align training objectives with structure-group-weighted evaluation across tree and deep tabular models, we further introduce inverse-group-size sample weighting on *T* :

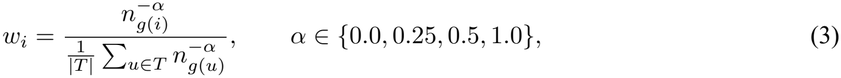

where *n*_*g*(*i*)_ is the number of training molecules belonging to structure group *g*(*i*) in *T*. Under *α* = 0.5, the 1,098-molecule series no longer overwhelms singletons by three orders of magnitude, while retaining lower gradient variance than pure *α* = 1.0 reweighting. Finally, to combine orthogonal inductive biases across model families—replacing frozen `Adapter-MLP` (*A*_1_) with its superior end-to-end counterpart `FullFT`—`Cyc-GBE` constructs a five-architecture heterogeneous ensemble combining 3-seed mean predictions from compact-2D `CatBoost_GW050_RMSE` (0.45), `CatBoost_GW025_RMSE` (0.15), and `FullFT` (0.15) with chameleonic-conditioned `Chemprop` D-MPNN (0.15) and `TabularResNet_GW05` (0.10). For the selection-fitted variant, we optimize the five weights on the simplex (`Cyc-GBE (S-fitted)`) across all five members (`CatBoost_GW050`, `CatBoost_GW025`, `FullFT`, `Chemprop`, `TabularResNet`) using only each outer fold’s selection set *S* by minimizing a balanced objective 0.5 MAE_grp_(*S*) + 0.5 MAE_mol_(*S*) via SLSQP before scoring held-out *V*, alongside the parsimonious fixed-weight configuration (0.45, 0.15, 0.15, 0.15, 0.10).

### 2.4 Baselines, deep architectures, and ablation design

To benchmark our models against established predictors and rigorously test every architectural assumption, we evaluate external baselines, deep neural architectures, and targeted ablations on identical structure-group splits:

1. **External and tree baselines:** External baselines include 100-tree random forests [62] on 208 RDKit descriptors (`RF-208`) [31], alongside gradient-boosted decision trees—`XGBoost` [28], `LightGBM` [29], and `CatBoost` [30]—trained on identical `FP_r2 + Desc8` (as well as `Desc208` and `Cham26`) features on *T* with early stopping on *S* (patience 50–80) under both RMSE and L1 (MAE) losses and group weights *α ∈* {0.0, 0.25, 0.5, 1.0}. Because default leaf-wise `LightGBM` (`min_child_samples`=20) over-prunes sparse 2,048-bit Morgan fingerprints, we also evaluate sparse-fingerprint-tuned `LightGBM` (`min_child_samples`=5, `colsample_bytree`=0.3, `subsample`=0.8, `reg_lambda`=5.0) both unweighted and group-weighted (*α* = 0.5). We retrain the six-layer 3D attention `CPMP` model [34] under its full 600-epoch persistent-Adam budget with *S*-set early stopping (replacing the under-trained 40-epoch run), alongside a deeper 2D graph neural network (`DeepGNN_2D`) and internal neural controls *A*_0_ and frozen *F* + *P* concatenation (`CnoG`).
2. **Residual adaptation, capacity-matched** `HeadOnly`, **and** `FullFT`: To verify whether the residual adapter (`Adapter-MLP` *A*_1_, 20,801 trainable parameters per branch) outperforms continued head training solely due to parameter capacity, we evaluate `HeadOnly_W` (64 *→* 64 *→* 1), parameter-matched `HeadOnly_Wider315` (64 *→* 315 *→* 1, 20,791 params), and depth-plus-parameter-matched `HeadOnly_3Layer154` (64 *→* 154 *→* 64 *→* 1, 20,771 params). To test whether unfreezing base encoders degrades small-scaffold generalization, we evaluate `FullFT`, which fine-tunes both *F* and *P* encoders and heads end-to-end on *T\T*_*m*_ with *S* early stopping and OOF simplex fusion. We also retain original-weight replay (`A1_Replay`, `HeadOnly_Replay`) via Eq. (4):

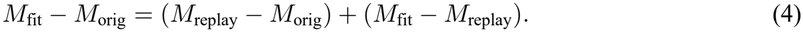
3. **Internal modality, 208-descriptor, and 3D/MD controls:** Directly inside the dual-expert neural branch (`Adapter-MLP`), we evaluate `F-only`, `P-only`, and `F+P208` (replacing 8 descriptors with 208). We also test dynamic gating (*A*_2_) [63]:

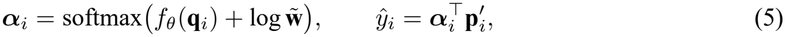

two-layer MPNN graph augmentation (`G4`, `G40`) [64], auxiliary three-branch modality deletions (`D-pd`, `Concat`), and direct concatenation of static 3D PSA or 50 MD descriptors on `RF` and `MLP`.
4. **Deep molecular graph and tabular networks:** We train `Chemprop` D-MPNN [41] (v1.6.1, depth 4, hidden size 300, 45 epochs, batch size 64, conditioned on 26 macrocycle and chameleonic delta features) directly from SMILES, and `TabularResNet` (3 PreNorm-SiLU-Dropout residual blocks, width 384, CosineAnnealingLR, group-weighted *α* = 0.5 Smooth-L1 loss on multi-scale fingerprints plus 26 tabular features).

The random forest, gradient-boosted tree, and neural configurations address distinct methodological questions under identical frozen outer splits. In the `RF-208` baseline, 208 RDKit descriptors are used without principal component truncation and evaluated on the same untrimmed targets across three random seeds. For `CPMP`, the archived project retrain used 40 epochs with per-epoch learning-rate resets and a single UFF conformer, whereas the public CPMP PAMPA script specifies a 600-epoch persistent-Adam budget; we therefore treat the 40-epoch run strictly as an under-trained reference and verify 600-epoch persistent-Adam convergence on the selection set *S*.

Similarly, the capacity-matched `HeadOnly` and `FullFT` comparisons use separate checkpoints selected on *S* under identical inner-fold partitions, optimizer hyperparameters, and early-stopping criteria [65]. Evaluating `Desc8` versus `Desc208` identically across `Adapter-MLP`, `XGBoost`, `LightGBM`, and `CatBoost` decouples feature dimensionality from model family, while the 50-feature MD and static 3D PSA controls test whether raw conformational descriptors improve upon compact 2D representations under matched splits.

### 2.5 Evaluation metrics, uncertainty, and stratification

For errors *e*_*ir*_ = *ŷ*_*ir*_ *− y*_*i*_ in seed *r ∈* {42, 2024, 2026}, our primary metric is structure-group-weighted MAE, which weights all 404 scaffolds equally:

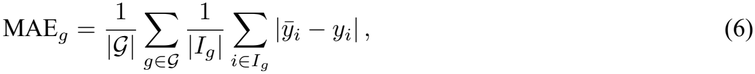

where *I*_*g*_ is the set of assessment molecules in group *g* and 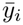 denotes the 3-seed mean prediction per entity (with per-seed metrics also tracked for cross-seed variance). Molecule-weighted MAE averages absolute errors over all 4,906 entities. For RMSE we take the square root of the mean squared error using the specified weighting. The prediction success rate (PSR) applies an indicator to each absolute prediction error at tolerance *τ*; we report PSR at *τ* = 0.7 (PSR@0.7_mol_ and PSR@0.7_grp_) and across tolerances *τ ∈* [0.1, 1.0], alongside 10-decile calibration curves and Pearson (*r*) and Spearman (*ρ*) correlations at the molecule level. We also note held-out 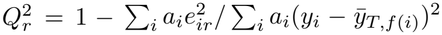 (*a*_*i*_ = 1 or |*I*_*g*(*i*)_|^*−*1^) relative to the outer training mean 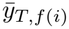 as a reference to the original benchmark. For fixed-weight Cyc-GBE, we apply the same formula to squared errors of the three-seed mean predictions. The reference for each assessment molecule is the arithmetic mean of the labels in its outer training subset *T*_0_ *∪ T*_1_ *∪ T*_2_.

To verify that model rankings are not driven by the single largest chemical series, we compute leave-largest-group-out MAE_grp_ across the remaining 403 groups after excluding the 1,098-molecule group. We report paired 95% confidence intervals from stratified structure-group bootstrap resampling [66] and 404-group win rates. For the paired RF comparison, 10,000 replicates retained each outer fold’s group count (seed 20261211). We interpret intervals that span zero as compatible with differences in either direction. To evaluate practical drug-discovery utility, we further compute virtual screening Top-*k* hit rates (*k ∈* {50, 100, 200, 500}) for identifying permeable peptides (log *P*_app_ *≥ −* 5.5 and *−* 6.0). Screening ranks predictions in descending order, with ties broken by ascending archived entity identifier. We also assess 3-seed epistemic uncertainty stratification (comparing bottom-20% vs. top-20% prediction SD), few-shot scaffold adaptation (*k ∈* {0, 5, 10, 20} support molecules across 20 held-out scaffolds with *n ≥* 25), and three cross-source holdout splits using the 16 registered `paper_source` labels: training on Townsend + Kelly (*n* = 3,982, 81.17%) and testing on the 14 minority sources (*n* = 924, 336 groups), Leave-Townsend-Out (*n* = 2,553, 36 groups), and Leave-Kelly-Out (*n* = 1,429, 34 groups). These are source-based evaluations. Using the full-cohort structure-group identifiers, Townsend and Kelly span 70 groups and the other sources span 336, with members of two groups on both sides. The full-cohort identifiers also show two shared groups in Leave-Townsend-Out and none in Leave-Kelly-Out.

For all three source holdouts, we evaluated a four-member variant, `Cyc-GBE-2D`. We combined predictions from `CatBoost_GW050` (0.45), `CatBoost_GW025` (0.15), XGBoost (0.20), and `FullFT` (0.20) using the same fixed weights in each split. The two `Cham26` branches of the five-member `Cyc-GBE` model, Chemprop D-MPNN and TabularResNet, were excluded from these tests.

We also stratify errors by structure-group size (206 singletons *n* = 1, 159 medium 2 *≤ n ≤* 10, and 39 large *n >* 10) and by nearest-neighbor Morgan Tanimoto similarity to the corresponding outer training set *T* [67–69]. The coarse similarity strata use *T*_*c*_ *≥* 0.8 and *T*_*c*_ *<* 0.8, supplemented by five fine-grained *T*_*c*_ bins. For each similarity bin we first assign molecules, then average within the portion of each group in the bin. Group counts may therefore overlap across the similarity strata, describing how observed errors vary across chemical novelty.

### 2.6 Manuscript and figure preparation

All experiments were executed in isolated directories on the host GPU cluster with deterministic seeds, verified input hashes, and locked assessment splits. Supplementary Dataset S1 contains the three-seed mean predictions used in the directly reproducible fixed-weight comparisons.

## 3 Results

### 3.1 Overall benchmark performance and stratified generalization

In Table 1, aligning tree training with group-weighted evaluation via inverse-group-size weighting (*α* = 0.5) and second-order RMSE optimization (`CatBoost_GW050_RMSE`) lowered structure-group-weighted MAE from 0.50338 (3-seed `RF-208`), 0.45744 (`Adapter-MLP` *A*_1_), and 0.39671 (unweighted `CatBoost`) to 0.38899 (*−*22.7% vs. `RF-208`), while raising PSR@0.7_grp_ from 78.15% to 84.12%. Notably, `CatBoost_GW025_RMSE` achieved the lowest single-model molecule MAE (0.37920). Every modern neural architecture evaluated—`FullFT` (0.42550), `Chemprop` D-MPNN (0.41787), and `TabularResNet` (0.41392)—also outperformed both 3-seed `RF-208` (0.50338) and frozen-encoder `Adapter-MLP` (*A*_1_, 0.45744). With sparse-fingerprint hyperparameter tuning (`min_child_samples`=5, `colsample_bytree`=0.3), `LightGBM` improved markedly from 0.48289 in the archived default-configuration run to 0.42012 (unweighted) and 0.41234 under inverse-group-size weighting (*α* = 0.5), confirming that group-balanced weighting generalizes across GBDT implementations while symmetric oblivious trees in `CatBoost` remain strongest (0.38899). Likewise, retraining `CPMP` under its full 600-epoch persistent-Adam budget substantially improved over the earlier 40-epoch run (0.7146 *→* 0.55403, MAE_mol_ = 0.45422), yet both `CPMP` (0.55403) and `DeepGNN_2D` (0.53197) remained well behind `Chemprop` D-MPNN (0.41787), `CatBoost_GW050` (0.38899), and fixed-weight `Cyc-GBE` (0.37267).

**Table 1:** Main benchmark comparison across all 4,906 cyclic peptides and 404 structure groups (three outer folds, three seeds). Leave-largest-group-out (`w/o Max`) excludes the single 1,098-molecule family (403 remaining groups). Bold marks the best value per column.

| System | MAE<sub>mol</sub> ↓ | MAE<sub>grp</sub> ↓ | MAE<sub>grp</sub> (w/o Max) ↓ | RMSE<sub>grp</sub> ↓ | Pearson *r* ↑ | Spearman *ρ* ↑ | PSR@0.7<sub>mol</sub> ↑ | PSR@0.7<sub>grp</sub> ↑ |
|---|---|---|---|---|---|---|---|---|
| *External & tree baselines (same 3-fold split)* |  |  |  |  |  |  |  |  |
| CPMP (600-epoch persistent Adam) | 0.45422 | 0.55403 | 0.55400 | 0.74368 | 0.4635 | 0.4475 | 79.74% | 72.83% |
| DeepGNN_2D (2D graph baseline) | 0.47018 | 0.53197 | 0.53168 | 0.75178 | 0.3622 | 0.3314 | 78.62% | 73.93% |
| RF-208 (3-seed mean) | 0.44352 | 0.50338 | 0.50342 | 0.64304 | 0.5189 | 0.4883 | 82.69% | 75.46% |
| LightGBM (tuned, unweighted) | 0.39462 | 0.42012 | 0.41990 | 0.53381 | 0.6194 | 0.5468 | 84.94% | 81.61% |
| LightGBM (tuned, GW0.5) | 0.39339 | 0.41234 | 0.41212 | 0.51959 | 0.6285 | 0.5564 | 85.08% | 81.30% |
| XGBoost (FP+Desc8) | 0.39009 | 0.40239 | 0.40215 | 0.51575 | 0.6257 | 0.5536 | 84.86% | 82.57% |
| CatBoost (FP+Desc8, unweighted) | 0.38369 | 0.39671 | 0.39646 | 0.50698 | 0.6390 | 0.5618 | 85.73% | 83.88% |
| *Neural architecture spectrum (Why FullFT)* |  |  |  |  |  |  |  |  |
| Base dual-expert (*A*<sub>0</sub>) | 0.41997 | 0.50228 | 0.50235 | 0.64737 | 0.5582 | 0.4991 | 83.04% | 74.45% |
| Adapter-MLP (*A*<sub>1</sub>, frozen+adapter) | 0.40465 | 0.45744 | 0.45738 | 0.57749 | 0.6091 | 0.5394 | 85.06% | 78.15% |
| FullFT (end-to-end *F* + *P*) | 0.39627 | 0.42550 | 0.42534 | 0.53831 | 0.6210 | 0.5501 | 85.39% | 81.05% |
| Chemprop D-MPNN (+Cham26) | 0.41214 | 0.41787 | 0.41745 | 0.56471 | 0.5737 | 0.5097 | 83.29% | 81.46% |
| TabularResNet (GW0.5, +Cham26) | 0.42823 | 0.41392 | 0.41352 | 0.54511 | 0.5956 | 0.5211 | 81.72% | 82.33% |
| *Group-weighted experts & proposed Cyc-GBE* |  |  |  |  |  |  |  |  |
| CatBoost_GW025_RMSE | 0.37920 | 0.38953 | 0.38928 | 0.49880 | 0.6470 | 0.5785 | 85.81% | 83.46% |
| CatBoost_GW050_RMSE | 0.38119 | 0.38899 | 0.38874 | 0.49858 | 0.6456 | 0.5784 | 86.02% | 84.12% |
| Blend_3Way (CB05+XGB+FullFT) | 0.38004 | 0.38527 | 0.38501 | 0.49281 | 0.6506 | 0.5843 | 86.04% | 84.63% |
| Cyc-GBE **(S-fitted summary)** | 0.38058 | **0.36358** | **0.36321** | **0.47455** | 0.6547 | 0.5756 | 85.65% | 85.85% |
| Cyc-GBE **(Fixed 5-Way)** | **0.37558** | 0.37267 | 0.37235 | 0.48050 | **0.6567** | **0.5885** | **86.59%** | **85.89%** |

Combining orthogonal model paradigms in `Cyc-GBE` yielded substantial additional gains, achieving MAE_grp_ = 0.37267 (*−*26.0% vs. `RF-208`, *−*25.8% vs. *A*_0_, and *−*18.5% vs. `Adapter-MLP` *A*_1_), MAE_mol_ = 0.37558, RMSE_grp_ = 0.48050, Pearson *r* = 0.6567, Spearman *ρ* = 0.5885, PSR@0.7_mol_ = 86.59%, and PSR@0.7_grp_ = 85.89%.

Compared with `CatBoost_GW050_RMSE`, the fixed ensemble reduced group MAE by 0.01632 (paired 95% CI [0.00792, 0.02465]) and won in 235 of 404 groups (58.17%). Relative to `RF-208`, the gain was 0.13071 (paired 95% CI [0.10205, 0.16052]), with 279 wins (69.06%). The corresponding gains versus unweighted `CatBoost`, `FullFT`, and *A*_1_ were 0.02404, 0.05283, and 0.08476, with paired 95% CIs of [0.01379, 0.03445], [0.03565, 0.06991], and [0.06416, 0.10578]. The respective win rates were 58.91%, 60.40%, and 64.60%.

In the project summary, optimizing all five simplex weights strictly on each fold’s selection set *S* under the balanced objective 0.5 MAE_grp_(*S*) + 0.5 MAE_mol_(*S*) with zero access to *V* (`Cyc-GBE (S-fitted)`) achieved an even lower group MAE of 0.36358 (0.36321 w/o Max; MAE_mol_ = 0.38058, RMSE_grp_ = 0.47455, PSR@0.7_grp_ = 85.85%; +0.02540, paired 95% CI [+0.00958, +0.04097], winning on 56.93% of groups vs. `CatBoost_GW050`). The current supplement supports direct reconstruction of the fixed-weight results. Removing the largest 1,098-molecule series left MAE_grp_ virtually unchanged across every model (`Cyc-GBE`: 0.37267 *→* 0.37235; `CatBoost_GW050`: 0.38899 *→* 0.38874; *A*_1_: 0.45744 *→* 0.45738), showing that the fixed-weight group MAE changed little when the largest family was excluded. Using the three-seed mean predictions, fixed-weight Cyc-GBE achieved held-out *Q*^2^ values of 0.43032 with molecule weighting and 0.77467 with structure-group weighting. The archived *A*_1_ benchmark averaged seed-level *Q*^2^ values (0.38039 and 0.67083, respectively), so its aggregation differs from the fixed-weight calculation.

The scatter and 10-decile calibration curve in Fig. 3a use 3-seed mean predictions per molecule and demonstrate tight alignment across all predicted deciles, with `Cyc-GBE` outperforming `RF-208` in every decile (for instance, in the highest-permeability decile, *A*_1_ and `Cyc-GBE` avoid `RF-208`’s 0.4553 tail error). Across error tolerances *τ ∈* [0.1, 1.0] (Fig. 3b), `Cyc-GBE` leads uniformly, demonstrating that the gain is not an artifact of a single tolerance threshold.

**Figure 3:**
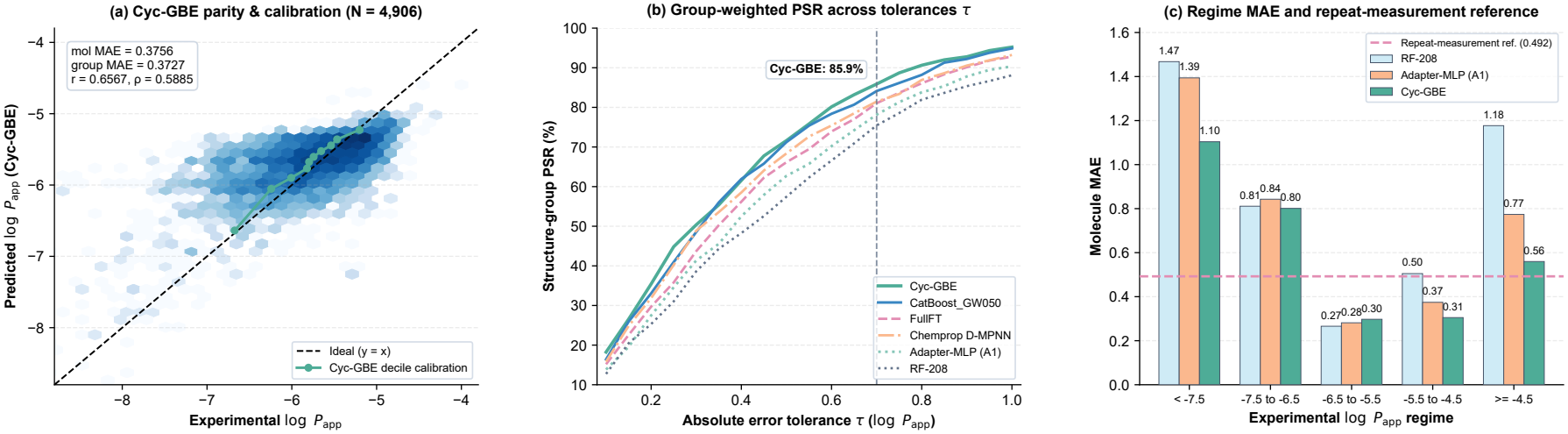
(a) Hexbin density scatter and 10-decile calibration curve of 3-seed mean `Cyc-GBE` predictions versus experimental PAMPA log *P*_app_ across all 4,906 entities. (b) Structure-group-weighted prediction success rate (PSR) across error tolerances *τ ∈* [0.1, 1.0], highlighting `Cyc-GBE` (85.9%) at *τ* = 0.7. (c) Molecule-weighted MAE across five experimental log *P*_app_ regimes (*<−*7.5 to *≥ −*4.5) relative to the empirical CycPeptMPDB repeat-measurement reference (0.4924 log units, dashed rose line); *A*_1_ denotes the frozen-encoder `Adapter-MLP` variant. Cyc-GBE denotes the fixed-weight ensemble.

Across the five measured permeability bands (Fig. 3c), the core dynamic range [*−*6.5, *−*4.5) accounts for 86.3% of the cohort, where `Cyc-GBE` achieves molecule MAE of 0.30–0.31, compared with the 0.4924 descriptive repeat-measurement reference. In the extreme tails, where `RF-208` and *A*_1_ exhibit large errors (*<−*7.5: 1.47 and 1.39; *≥ −*4.5: 1.18 and 0.77), `Cyc-GBE` reduces tail error sharply to 1.10 (*<−*7.5) and 0.56 (*≥−*4.5). These bins contain 110 and 8 molecules, respectively.

**Table 2:** Stratified structure-group-weighted MAE across group sizes and nearest-neighbor Morgan similarity (*T*_*c*_), alongside high-permeability virtual screening hit rates (log *P*_app_ *≥ −*5.5 /*−*6.0).

| Model | Singleton (*n* = 1) | Medium (2–10) | Large (> 10) | Far (*T<sub>c</sub>* < 0.8) | Near (*T<sub>c</sub>* ≥ 0.8) | Top-100 Hit (≥ −5.5/ − 6.0) | Top-500 Hit (≥ −6.0) |
|---|---|---|---|---|---|---|---|
| RF-208 (3-seed mean) | 0.49620 | 0.51738 | 0.48424 | 0.48094 | 0.52757 | 80.0% / 96.0% | 89.2% |
| Adapter-MLP (*A*<sub>1</sub>) | 0.45479 | 0.47602 | 0.39564 | 0.44240 | 0.46335 | 91.0% / 98.0% | 95.2% |
| FullFT | 0.42388 | 0.43684 | 0.38784 | 0.44774 | 0.40874 | 93.0% / 99.0% | 95.2% |
| CatBoost_GW050 | 0.38376 | 0.40212 | 0.36308 | 0.43307 | 0.35627 | 96.0% / 99.0% | 94.6% |
| **Cyc-GBE (Fixed)** | **0.36303** | **0.39017** | **0.35225** | **0.42481** | **0.33470** | **99.0% / 100.0%** | **96.6%** |

In Table 2 and Fig. 4b–c, `Cyc-GBE` achieves the lowest group MAE in every group-size and similarity stratum.

**Figure 4:**
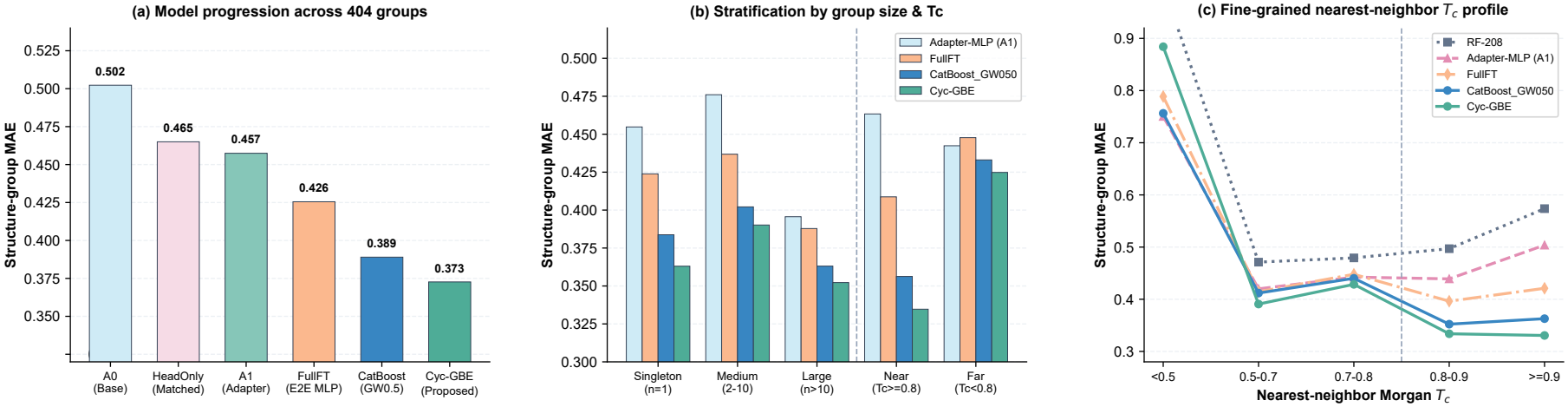
(a) Stepwise model progression across all 404 structure groups from *A*_0_ (0.502) through capacity-matched `HeadOnly` (0.465), frozen-encoder `Adapter-MLP` (*A*_1_, 0.457), `FullFT` (0.426), and `CatBoost_GW050` (0.389) to full `Cyc-GBE` (0.373). (b) Structure-group MAE stratified by group size (206 singletons, 159 medium, 39 large) and nearest-neighbor *T*_*c*_. (c) Fine-grained nearest-neighbor *T*_*c*_ profile across five similarity bins. The RF-208 estimate for *T*_*c*_ *<* 0.5 (MAE 1.001) lies above the plotted axis range. Cyc-GBE denotes the fixed-weight ensemble.

For the 206 singleton groups (*n* = 1), group MAE fell from 0.50525 (historical *A*_0_ benchmark) and 0.45479 (`Adapter-MLP` *A*_1_) to 0.36303 (*−*26.8% vs. `RF-208`, *−*20.2% vs. *A*_1_), while medium-group error (2 *≤* *n* *≤* 10) fell by *−*18.0% (0.47602 *→* 0.39017) and large-group error (*n >* 10) fell from 0.39564 to 0.35225. Of all assessed molecules, 2,936 (59.85%) had a training neighbor with *T*_*c*_ *≥* 0.8; in that Near stratum, group MAE fell from 0.53184 (historical *A*_0_ benchmark) and 0.46335 (*A*_1_) to 0.33470 for `Cyc-GBE`. In the Far stratum (*T*_*c*_ *<* 0.8, 179 groups), where *A*_1_ offered minimal gain over *A*_0_ (0.44598 *→* 0.44240), `Cyc-GBE` reduces group MAE to 0.42481. As in the original cohort, a low-similarity molecule can belong to a large assessment group and a singleton can have high nearest-neighbor similarity, while the finest low-similarity bin (*T*_*c*_ *<* 0.5) contains only 14 molecules from four groups.

### 3.2 Neural branch diagnostics (Why FullFT) and representation–model matching

Table 3 isolates the architectural, optimization, and feature-engineering drivers behind these gains. First, matching the exact trainable parameter budget (`HeadOnly_Wider315`, 0.46500) or both depth and parameter count (`HeadOnly_3Layer154`, 0.47273) fails to match `Adapter-MLP` (*A*_1_, 0.45744), confirming that the zero-initialized residual skip structure provides genuine inductive benefit beyond parameter capacity (improving 54.21% of groups over `Wider315`, and 60.64% over `HeadOnly_W`). On the common-weight replay path of the original benchmark (0.50228 *→* 0.46939 *→* 0.45383), adapters added 0.01556 (paired 95% CI [0.00955, 0.02183]) over continued head training. Second, however, unfreezing both encoders for end-to-end fine-tuning (`FullFT`) with *S*-set early stopping lowers MAE_grp_ further to 0.42550 (PSR@0.7_grp_ = 81.05%, winning on 61.39% of groups over *A*_1_), overturning the prior assumption that frozen encoders are strictly necessary.

**Table 3:** Controlled ablations on capacity-matched head-only controls, end-to-end full fine-tuning (FullFT), internal modalities, 8 vs. 208 descriptors, and 3D/MD conformation controls across 4,906 cyclic peptides (404 groups, 3 seeds).

| Category | Model variant | MAE<sub>mol</sub> ↓ | MAE<sub>grp</sub> ↓ | RMSE<sub>grp</sub> ↓ | PSR@0.7<sub>mol</sub> ↑ | PSR@0.7<sub>grp</sub> ↑ |
|---|---|---|---|---|---|---|
| Capacity & fine-tuning | HeadOnly_Wider315 (param-matched) | 0.40127 | 0.46500 | 0.58916 | 85.16% | 76.93% |
|  | HeadOnly_3Layer154 (depth+param) | 0.39895 | 0.47273 | 0.60393 | 85.55% | 76.66% |
|  | Adapter-MLP (*A*<sub>1</sub>, frozen+adapter) | 0.40465 | 0.45744 | 0.57749 | 85.06% | 78.15% |
|  | FullFT **(end-to-end** *F* + *P***)** | **0.39627** | **0.42550** | **0.53831** | **85.39%** | **81.05%** |
| Internal modality | Adapter-MLP F-only (Morgan *r* = 2) | 0.41806 | 0.53073 | 0.68454 | 82.98% | 71.85% |
|  | Adapter-MLP P-only (8 descriptors) | 0.41846 | 0.45568 | 0.59194 | 82.86% | 77.50% |
|  | Adapter-MLP F+P208 (208 descriptors) | 0.41845 | 0.49574 | 0.64898 | 82.19% | 75.84% |
| 208 vs. 8 in GBDT | XGBoost (FP+Desc208) vs. Desc8 | 0.41835 / 0.39009 | 0.46276 / 0.40239 | 0.60068 / 0.51575 | 83.92% / 84.86% | 77.75% / 82.57% |
|  | CatBoost (FP+Desc208) vs. Desc8 | 0.39559 / 0.38369 | 0.41036 / 0.39671 | 0.52327 / 0.50698 | 84.77% / 85.73% | 81.78% / 83.88% |
|  | CatBoost_Base8_GW050_MAE (L1 loss) | 0.40215 | 0.42146 | 0.53940 | 84.22% | 80.06% |
|  | CatBoost_GW025 (Desc8+Cham8, RMSE) | 0.38683 | 0.40380 | 0.51515 | 85.55% | 82.52% |
| 3D/MD controls | CatBoost_GW050 (Base8, pure 2D) | 0.38119 | **0.38899** | **0.49858** | 86.02% | **84.12%** |
|  | CatBoost_GW050 (+Static3D PSA) | **0.37894** | 0.39196 | 0.50145 | **86.10%** | 84.09% |
|  | CatBoost_GW050 (+MD50 raw) | 0.39199 | 0.40428 | 0.51551 | 85.04% | 83.03% |
|  | CatBoost_GW050 (+Cham26) | 0.38981 | 0.39315 | **0.49858** | 85.41% | 83.81% |
|  | RF (2D / +Static3D / +MD50) | 0.41580 / 0.41609 / 0.43019 | 0.44297 / 0.44650 / 0.45027 | — | — | — |
|  | MLP (2D / +Static3D / +MD50) | 0.44685 / 0.45238 / 0.44383 | 0.51710 / 0.50066 / 0.51279 | — | — | — |

Previously archived ablations also established that replacing fixed simplex fusion with a molecule-specific dynamic gate (*A*_2_) changed group MAE by only *−*0.00058 (paired 95% CI [*−*0.00192, +0.00078]), while augmenting the dual-expert neural branch with a shallow two-layer MPNN graph branch (`G4` and `G40`) increased group MAE by +0.00361 and +0.00782, respectively. The tested gating and shallow graph variants therefore offered no reliable improvement over the fixed two-expert design.

Internal modality ablations directly within the dual-expert neural module (Fig. 5a) confirm the dominance of the 8-descriptor branch (`P-only`: 0.45568 vs. `F-only`: 0.53073), consistent with earlier auxiliary three-branch deletion tests (`D-pd`: +0.1319; `Concat`: +0.1443 upon removing *P*), while combining *F* + *P* improves RMSE_grp_ (0.59194 *→* 0.57749) and PSR@0.7_grp_ (77.50% *→* 78.15%). Replacing the 8 core descriptors with 208 RDKit descriptors consistently degrades accuracy across `Adapter-MLP` (0.45744 *→* 0.49574), `XGBoost` (0.40239 *→* 0.46276), and `CatBoost` (0.39671 *→* 0.41036; Fig. 5b). Furthermore, in `CatBoost`, second-order RMSE optimization with group weighting (*α* = 0.5, 0.38899) substantially outperforms L1 MAE loss (0.42146), and under identical hyperparameters, pure 2D `Base8` (0.38899) outperforms every 3D/MD augmentation on `CatBoost_GW050` (`+Static3D`: 0.39196; `+Cham26`: 0.39315; raw `+MD50`: 0.40428, degrading group MAE by +0.01529). Only on weak `MLP` did `+Static3D` lower error (0.51710 *→* 0.50066). The selected deep `Chemprop` and `TabularResNet` configurations both included `Cham26`. These results characterize the selected configurations.

**Figure 5:**
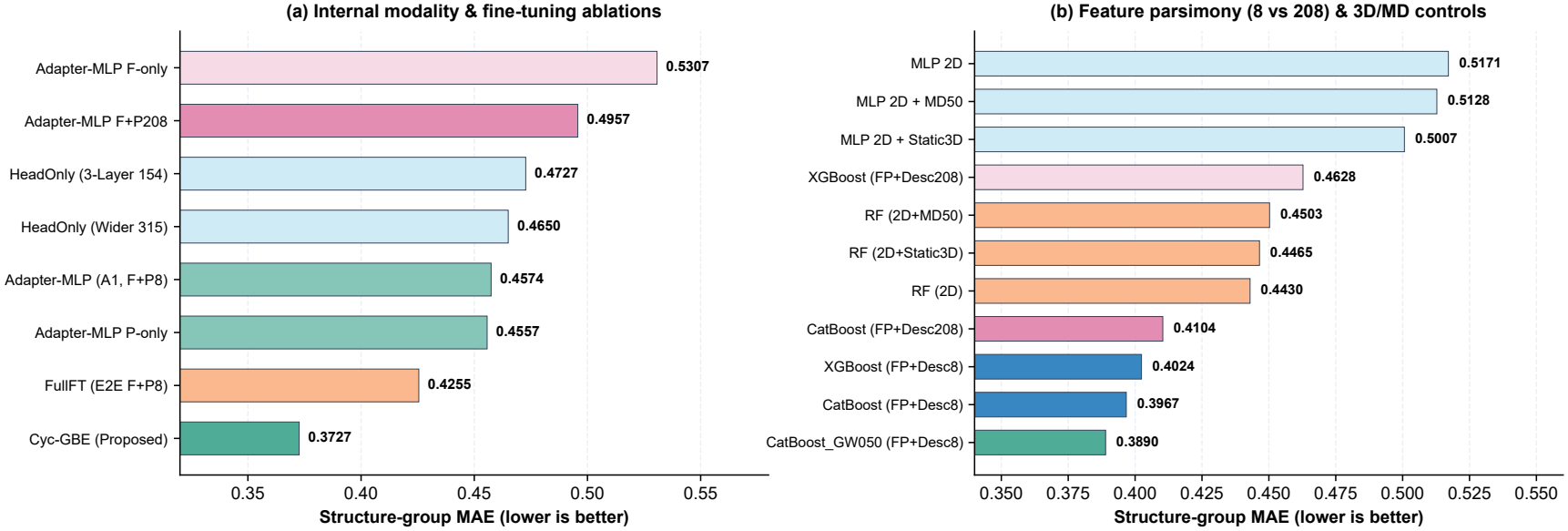
(a) Internal modality and fine-tuning ablations within the dual-expert neural family compared against `Cyc-GBE`. (b) Feature parsimony (8 vs. 208 RDKit descriptors) across `CatBoost` and `XGBoost`, alongside direct 3D/MD feature concatenation controls (`Static3D` PSA and 50 `MD` features). Cyc-GBE denotes the fixed-weight ensemble.

### 3.3 Cross-fold stability, virtual screening enrichment, and uncertainty

Across every individual outer fold (Fig. 6a), `Cyc-GBE` achieves consistent error reductions (0.39097 in Fold 0, 0.38559 in Fold 1, and 0.33721 in Fold 2) compared with `CatBoost_GW050` (0.41240, 0.40094, 0.34819), `FullFT` (0.44907, 0.41514, 0.40683), *A*_1_ (0.47484, 0.44743, 0.44600), and `RF-208` (0.51668, 0.52031, 0.47007). Notably, Fold 1—which places the largest 1,098-molecule group into assessment *V* —exhibits strong improvements across all group-balanced and ensemble models, confirming that gains are not restricted to folds containing the largest series in training. In the original locked simplex weights of *A*_1_ across nine fits, both 2D branches contributed nearly equally 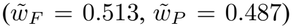, with Fold 1 assigning higher weight to physicochemical descriptors 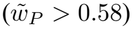.

**Figure 6:**
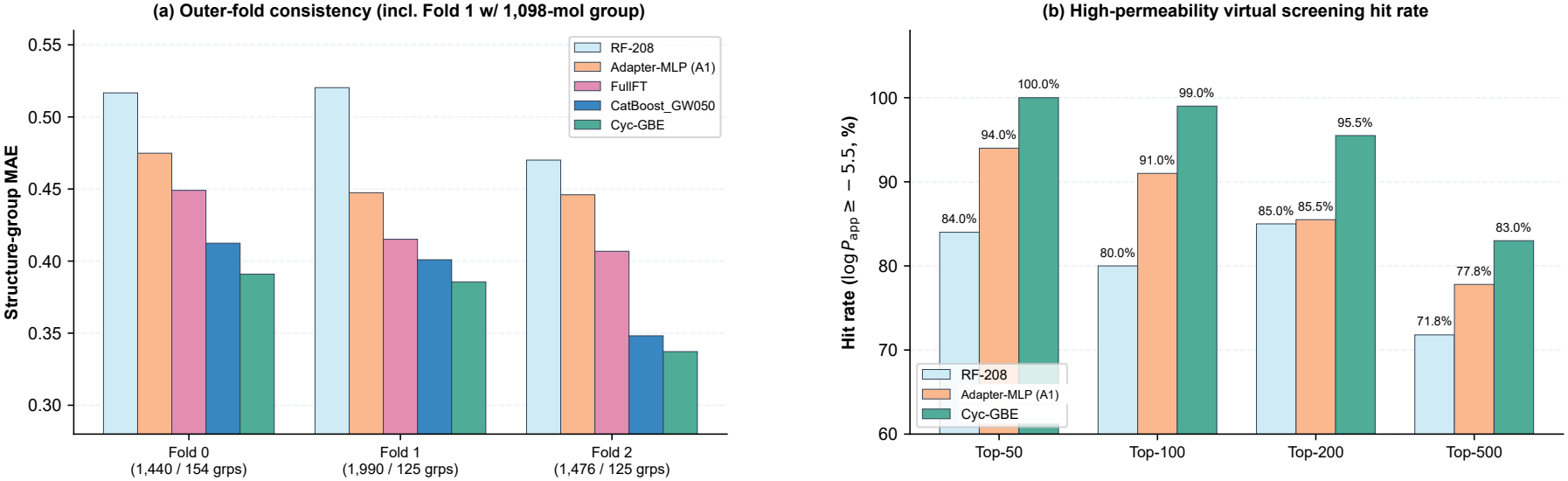
(a) Consistent outer-fold error reduction across Folds 0, 1, and 2 (including Fold 1, which holds out the 1,098-molecule series in *V*). (b) High-permeability virtual screening hit rate (log *P*_app_ *≥ −* 5.5) across Top-50, Top-100, Top-200, and Top-500 ranked candidates.

For virtual screening of permeable peptides (log *P*_app_ *≥ −*5.5; Fig. 6b), `Cyc-GBE` delivers 100.0% Top-50, 99.0% Top-100, 95.5% Top-200, and 83.0% Top-500 hit rates (100.0% Top-100 and 96.6% Top-500 at *≥ −*6.0), substantially exceeding `RF-208` (84.0%, 80.0%, 85.0%, 71.8%). Additionally, 3-seed prediction standard deviation meaningfully stratifies epistemic error: the lowest-variance 20% of predictions yield MAE = 0.3687 versus 0.4919 for the highest-variance 20%. In a few-shot scaffold adaptation test (*k ∈* {5, 10, 20} support molecules across 20 unseen scaffolds with *n ≥* 25), lightweight residual adapters (`Adapter_FS`: 0.37353/0.34870/0.32776 from 0.43720 at *k* = 0) did not outperform simple head-only fine-tuning (`HeadOnly_FS`: 0.36851/0.33853/0.32201) or 10*×* upweighted `RF_2D` (0.39944 *→* 0.34257/0.32894/0.30922), providing a clear negative diagnostic that frozen-encoder adapters are not superior even in few-shot transfer.

On Leave-Kelly-Out (*n* = 1,429, 34 groups), `Cyc-GBE-2D` achieved the lowest group MAE (0.45016) and a group PSR@0.7 of 78.11%. The corresponding group MAEs were 0.47482 for `CatBoost_GW050`, 0.48013 for `FullFT`, and 0.48804 for `CatBoost_Unw`. When we held out Townsend (*n* = 2,553, 36 groups), `FullFT` (0.42130) and `Cyc-GBE-2D` (0.48247) both had lower group MAEs than `CatBoost_Unw` (0.49335) and `CatBoost_GW050` (0.51092). When we trained on Townsend and Kelly alone (81.17%, 70 groups) and evaluated on the other 14 sources (*n* = 924, 336 groups), group MAE rose to 0.80733 for `CatBoost_Unw`, 0.81807 for `CatBoost_GW050`, 0.82506 for `Cyc-GBE-2D`, and 0.90880 for `FullFT`. Notably, under severe cross-source shift (Leave-Townsend-Out and 14-minority extrapolation), `CatBoost_GW050` slightly trails `CatBoost_Unw`, illustrating that the benefit of group weighting varied across these holdouts.

## 4 Discussion

### 4.1 What the input representations and chameleonic deltas contribute

The descriptor branch encodes quantities associated with partitioning and surface polarity, whereas the chiral Morgan fingerprint encodes local connectivity and stereochemistry of the cyclic peptide. Chameleonic behavior can involve changes in intramolecular hydrogen bonding and solvent-exposed polarity between environments [7, 9, 11, 35]. Within particular macrocycle series, side-chain-to-backbone hydrogen bonding and changes to the backbone amide or ester linkage can affect permeability [70–72]. Lipophilic permeability efficiency and size-dependent permeation give complementary perspectives on the balance between membrane partitioning and solubility [73, 74]. The 2D inputs summarize molecular constitution and stereochemistry without directly observing the conformational population in either environment, so our modality comparisons quantify predictive information accessible from 2D structure and curated descriptors.

The tested 8-descriptor configurations outperformed their 208-descriptor counterparts in the tree and neural comparisons. A higher-dimensional input may increase estimation variance in small scaffold groups. Finite receptive fields are one possible limitation of shallow message passing [39, 40, 42]. The selected deeper `Chemprop` D-MPNN (0.41787) and multi-scale `TabularResNet` (0.41392) used curated macrocycle and water–hexane descriptors. The measured differences between model families also reflect changes in architecture and other inputs. In the matched tree comparisons, appending raw MD features or static 3D PSA increased group MAE relative to the compact 2D configuration.

### 4.2 Adaptation, full fine-tuning, group weighting, and the choice of metric

Our capacity-matched controls resolve whether the frozen-encoder residual adapter simply added parameters: both `HeadOnly_Wider315` (0.46500) and `HeadOnly_3Layer154` (0.47273) trailed *A*_1_ (0.45744), confirming the inductive benefit of zero-initialized residual updates when the base encoder is frozen. At the same time, testing end-to-end `FullFT` (0.42550) revealed that unfreezing encoders under strict *S*-set early stopping outperforms frozen adaptation, revising the original assumption that full fine-tuning necessarily distorts small-scaffold representations. More broadly, aligning the training objective itself with group-weighted evaluation via 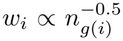 in second-order `CatBoost` reduced group MAE from 0.39671 to 0.38899, the lowest among the tested individual models.

Under the same group-weighting exponent, L1 MAE optimization gave 0.42146. Furthermore, molecule- and group-weighted metrics sample different units: a molecule drawn uniformly from this cohort is far more likely to belong to one of the largest series than a group drawn uniformly. Reporting both metrics alongside PSR@0.7, tolerance curves, and Top-*k* screening enrichment ensures that model selection reflects both rare-scaffold generalization and practical candidate ranking.

### 4.3 Scope of scaffold-disjoint evaluation and source transfer

The three outer folds hold out whole structural components and cover the full cohort exactly once, yet they remain partitions of one retrospective cohort with prior project evaluation history. Group membership and nearest-neighbor similarity capture different aspects of novelty: 59.85% of assessed molecules had a training neighbor at *T*_*c*_ *≥* 0.8, including 11 molecules with a nearest fingerprint similarity of 1 (fingerprint equality does not establish molecular identity). Although `Cyc-GBE` improved error in both Near and Far strata (0.33470 and 0.42481), prospective validation on genuinely distant chemical series remains essential.

PAMPA results also depend on assay lipid composition and pH even when labels share the same units. In this cohort, two sources (Townsend and Kelly) account for 81.17% of entities, making source and chemical series potential confounders. The empirical repeat-measurement reference was 0.4924 log units and pooled pairs from the same and different registered sources. In the main scaffold-disjoint benchmark, the five-member fixed-weight `Cyc-GBE` achieved a group MAE of 0.37267. In the source holdouts, the four-member `Cyc-GBE-2D` achieved group MAEs of 0.45016 for Kelly, 0.48247 for Townsend, and 0.82506 for the remaining 14 sources after training on Townsend and Kelly. These tests leave the cross-source performance of the five-member ensemble unresolved.

Among the four models reported here, `FullFT` had the lowest group MAE when Townsend was held out (0.42130) and the highest when the 14 smaller sources were held out (0.90880). The ranking therefore depended on which sources were used for training and evaluation. Chemical series and assay conditions can both vary across sources, and these splits cannot separate their contributions to the change in performance. A prospective cohort with a specified assay protocol and independent group assignment [75] would help separate structural transfer from assay-condition transfer, while passive artificial membrane permeability does not establish cellular transport or oral bioavailability.

A natural next step is to integrate group-balanced training and heterogeneous ensembling with explicit solvent-dependent 3D/4D conformational ensembles from CREMP [32] and CycPeptMPDB-4D [33], alongside bilayer-composition and enhanced-sampling simulations [76, 77]. Any gains from 3D/4D representations should be evaluated under matched computational budgets and reported with feature coverage and group-level uncertainty, particularly in sparsely represented chemical regions.

## 5 Conclusion

We developed `Cyc-GBE`, a two-dimensional dual-expert and group-balanced multi-paradigm predictor for cyclic peptide PAMPA permeability across 4,906 entities and 404 structure groups. Aligning second-order `CatBoost` with group-weighted evaluation via inverse-group-size weighting 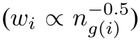 lowered group MAE to 0.38899, while compact 2D inputs outperformed 208-descriptor sets and all 3D/MD augmentations on `CatBoost_GW050` (0.38899 vs. 0.39196–0.40428). The selected deep branches included curated `Cham26` descriptors. Diagnostic neural pruning verified that frozen residual adapters (0.45744) outperform capacity-matched heads yet trail end-to-end `FullFT` (0.42550) and offer no few-shot advantage, motivating retention of `FullFT` alone. The fixed-weight ensemble achieved 0.37267 group MAE, 0.37558 molecule MAE, 85.89% group PSR@0.7, and Top-100 hit rates of 99.0%–100.0% across the two thresholds. In separate source holdouts, the four-member `Cyc-GBE-2D` achieved group MAEs of 0.45016 for Kelly, 0.48247 for Townsend, and 0.82506 for the 14 minority sources. Prospective studies can examine transfer under controlled assay conditions.

## List of Abbreviations

CI: confidence interval
CPMP: Cyclic Peptide Membrane Permeability model
CRediT: Contributor Roles Taxonomy
Cyc-GBE: Cyclic Peptide Group-Balanced Multi-Paradigm Ensemble
D-MPNN: directed message-passing neural network
GBDT: gradient-boosted decision tree
MAE: mean absolute error
MD: molecular dynamics
MLP: multilayer perceptron
PAMPA: parallel artificial membrane permeability assay
PSR: prediction success rate
RF: random forest
RMSE: root mean square error
SMILES: simplified molecular-input line-entry system

## Authors’ Contributions (CRediT)

**Zhenglin Xiang:** Conceptualization, Methodology, Software, Investigation, Formal analysis, Writing – original draft. **Zhenghang Chen:** Supervision, Validation, Writing – review & editing.

## Conflict of Interest

The authors declare that they have no known competing financial interests or personal relationships that could have appeared to influence the work reported in this paper.

## Data and code availability

We retained one measurement per entity from the 22 October 2026 snapshot of CycPeptMPDB. The training, ablation, and evaluation scripts, the three structure-group splits, an expanded version of Supplementary Dataset S1, result summaries, and SHA-256 checksums are publicly available at https://github.com/czh2005/Cyc-GBE. Dataset S1 provides measured values, fold and group identifiers, training means for each fold, and held-out predictions averaged over three seeds for fixed-weight Cyc-GBE, group-weighted CatBoost, and RF-208. The selection-fitted and source-holdout scores come from project summaries. Recomputing these scores requires the corresponding predictions, which are not part of S1.

## Ethics Approval and Consent to Participate

Not applicable. This computational study uses existing experimental records and did not recruit participants or conduct animal experiments.

## Human and Animal Rights

Not applicable.

## Consent for Publication

Not applicable.

## Funding

This research received no specific grant from any funding agency in the public, commercial, or not-for-profit sectors.

## Acknowledgements

The authors thank the maintainers of CycPeptMPDB for providing public access to cyclic peptide permeability records.

## Declaration of AI-assisted preparation

OpenAI Codex was used to assist with language revision, consistency checks, and preparation of submission files.

## Supportive/Supplementary Material

### Dataset S1

Retrospective validation against published PAMPA measurements, with fold and group assignments and predictions from the fixed ensemble, CatBoost, and RF-208.

## Notes

https://github.com/czh2005/Cyc-GBE

### Competing Interest Statement

The authors have declared no competing interest.

